# Identification of hundreds of novel long noncoding transcripts in sepsis and association with modification of neighbor gene expression

**DOI:** 10.64898/2026.11.24.768561

**Authors:** Mslmane Alaa, Mambu-Mambueni Hendrick, Fleuriet Jérôme, Heming Nicholas, Vandiedonck Claire, Bacq-Daian Delphine, Besse Céline, Deleuze Jean-François, Rottmann Martin, Annane Djillali, Garchon Henri-Jean, RHU RECORDS

## Abstract

Sepsis is a highly prevalent life-threatening syndrome caused by a dysregulated immune response following an infection and leading to vital organ failure. Long noncoding RNA (LncRNAs) have appeared as major regulators of protein-coding gene (PCG) expression. Many lncRNA genes have been identified in stress conditions, notably including cancer and myocardial infarction. However, a systematic search of novel lncRNAs has not been yet conducted in sepsis. Herein, we aimed to identify novel lncRNAs in this prototypic stress condition.

A modular framework was established to assemble transcripts by combining short and long-read sequencing data. The transcripts were then cataloged through comparative evaluation with annotated genes in *Gencode v49*. We listed 777 novel long noncoding Sepsis-Associated Transcripts (SEATs) corresponding to 705 novel genes. They exhibited genomic characteristics similar to those of known lncRNAs, when compared to PCGs. Remarkably, we observed a highly significant co-expression of 131 SEAT genes with their neighbor genes, including both lncRNA genes and PCGs. Most of these coregulated cis-PCGs were involved in epigenetic pathways. Furthermore, 21 cis co-expressed genes showed reciprocal redistribution of transcript usage depending on the expression level, low or high, of their SEAT gene partner. We validated the existence of these SEAT in an external cohort of sepsis patients but also observed that most of SEATs were not expressed in either blood of patients with systemic lupus erythematosus, a disease associated with sterile systemic inflammation or with type 1 diabetes (T1D), a chronic autoimmune disease targeted at the insulin-producing cells of the pancreas.

Beyond significantly increasing the catalogue of human genes, our findings provide a unique resource for better understanding the complex regulatory RNA networks at play in the pathophysiology of sepsis.

## Introduction

Long noncoding RNAs (LncRNAs), are a class of transcripts with limited or no coding potential that exceed 200 base pairs in length (Esteller, 2011; Mattick et al., 2023; Rinn & Chang, 2012). They are involved in a wide range of regulatory processes, comprising chromatin remodeling, RNA processing, transcriptional and post-transcriptional regulation (Rinn & Chang, 2012). LncRNA genes are currently the only growing class of human genes. Several studies in stress conditions, including cancer, myocardial infraction, cardiomyopathy and heart failure (Cabili et al., 2011; Firat et al., 2023; Iyer et al., 2015; Ounzain et al., 2015a; Zhu et al., 2021) have thus identified novel unannotated long noncoding transcripts.

Sepsis is a complex life-threatening syndrome driven by dysregulation of the host immune response to an infection, leading to oxidative stress and multi-organ failure (Singer et al., 2016). Despite remarkable advancements in medical care, sepsis remains a major medical emergency, accounting for more than 31 % of worldwide mortality (Gray et al., 2025). Accordingly, it has been recognized as a global public health priority by the World Health Organization (WHO) (Rudd et al., 2020; World Health Organisation, 2020).

LncRNAs have been implicated in a broad spectrum of diseases including cancer, metabolic disorder, cardiovascular disease and sepsis (Dubey et al., 2026; Yang et al., 2025). In the context of sepsis, lncRNAs have emerged as potential modulators of inflammatory response (MALAT1, lncRNA E33), gene regulation (lncRNA MIR210HG, linc-ATP13A4–8, lincKIAA1737–2, AL132709.5, CTC-459I6.1 and IL7R), disease progression (ZFAS1) and severity (NEAT1) (H. Chen et al., 2021; Dai et al., 2017; Ho et al., 2016; Q. Huang et al., 2018; S. Huang et al., 2017; Reddy et al., 2014; Yang et al., 2025; Zheng et al., 2021).

In the present study, considering that sepsis is a prototypic stress condition, we aimed at identifying novel lncRNAs expressed in blood cells from sepsis patients as exhaustively as possible.

## Results

### Genome-wide discovery of novel long noncoding sepsis-associated transcripts (SEATs)

We developed a stringent filtering pipeline for assembling transcripts from 10 samples that integrated bulk short (349 million reads) and long-read (175 million reads) RNA-seq data, relying on *Gencode v49* release (Supplementary Table S1, S2, S3). Based on the transcript length over 200 bp and the coverage greater than 2, an assembly of 28402 transcripts was generated and compared to annotated transcripts and genes of G*encode v49*. Out of the 15 classes, only u (intergenic), i (intronic), x (natural antisense transcript) and y (reference transcript within query intron) were consistent with the characteristics of novel lncRNA loci and were retained. As a result, a total of 1311 candidate lncRNAs were obtained. Furthermore, after testing their coding potential, a non-redundant transcripts dataset consisting of 1011 long noncoding SEATs genes (1088 transcripts) was selected. As threshold to distinguish expressed genes, we retained 25585 genes including annotated (coding and lncRNAs) and novel (SEATs) with total count across all samples exceeded the number of samples. Finally, we identified 705 long noncoding SEATs genes corresponding to 777 long noncoding SEATs (Figure 1A).

**Figure 1.**
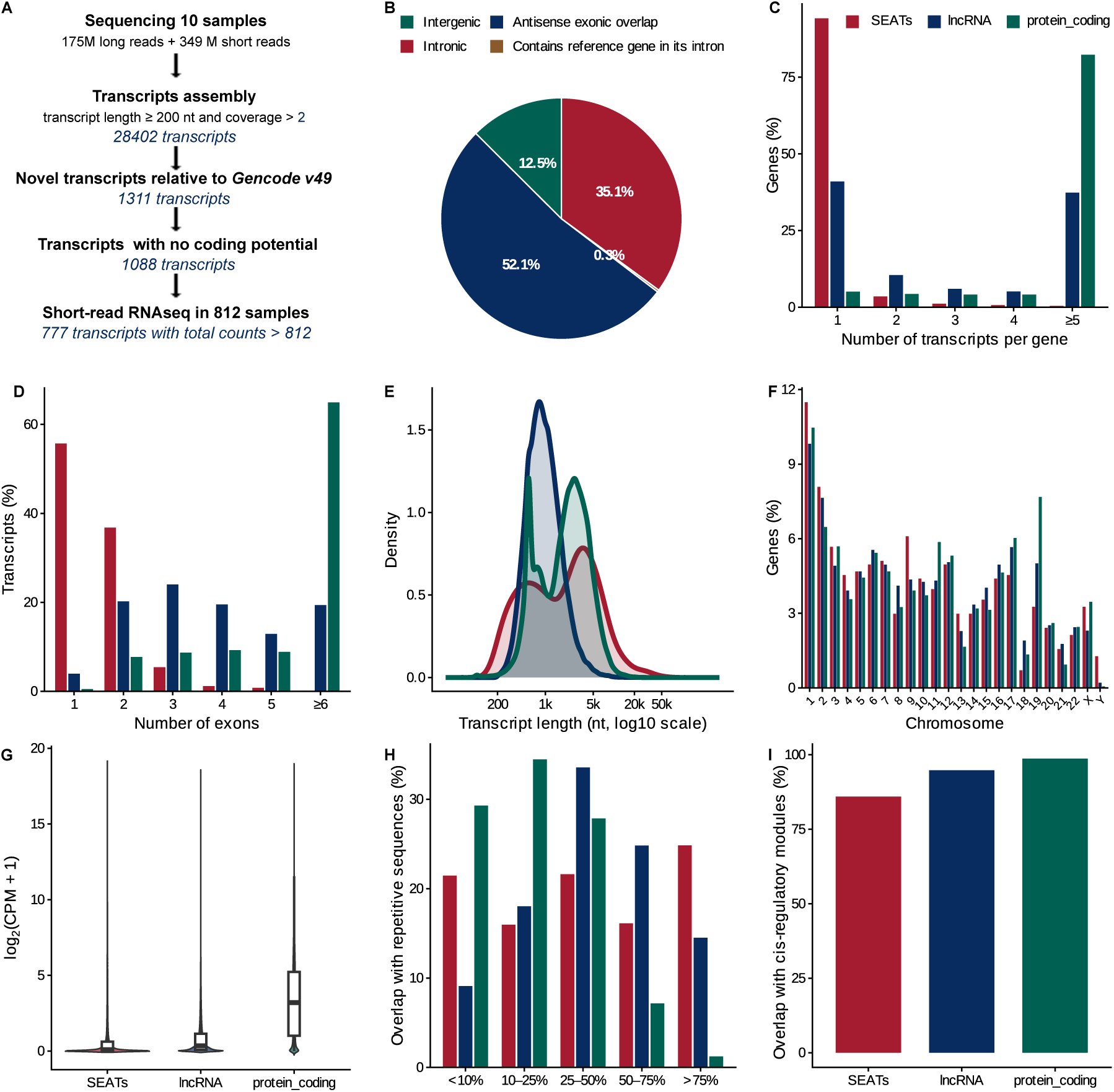
Features of long noncoding SEAT genes compared to annotated genes (protein-coding and lncRNAs). (A) Filtering strategy for long noncoding SEAT identification. (B) Genomic location of long noncoding SEATs relative to known genes. (C) Number of transcripts per gene. (D) Number of exons par gene. (E) Transcript length. (F) Chromosomal distribution. (G) Abundance. (H) Percentage of gene overlapping with repetitive sequences. For each transcript the percentage of bases covered by repetitive elements was computed relative to the transcript length; for genes with more than one transcript, the largest percentage was considered. (I) Percentage of genes overlapping cis-regulatory modules defined as in *ReMap v22*.

Most of these long noncoding SEATs were antisense (52.1%) or intronic (35.1%) or intergenic (12.5%) (Figure 1B). Consistent with previous reports (Palma et al., 2025), long noncoding SEATs genes, similar to annotated lncRNAs, displayed fewer transcript isoforms per gene than protein coding genes (Figure 1C). Likewise, SEATs tended to have less exons than protein-coding transcripts. Accordingly, 97.92% of SEATs and 48.17% of annotated lncRNAs contained less than 4 exons, compared to only 16.91% of protein-coding transcripts (Figure 1D). Additionally, we found that both long noncoding SEATs and protein-coding transcripts shifted toward longer transcript sizes compared to annotated lncRNAs. The average length of long noncoding SEATs and proteins-coding transcripts was 3153 nt and 2418 nt respectively, while mean length of annotated lncRNAs was 1129 nt (Figure 1E).

At the whole genome level, long noncoding SEAT genes were distributed randomly across the chromosomes as annotated lncRNAs and protein-coding genes (Figure 1F). Furthermore, long noncoding SEATs genes and annotated lncRNAs were expressed at lower levels compared to protein-coding genes (Figure 1G). On the other hand, the percentage of genes overlapping with repetitive sequences was higher among long noncoding SEAT and lncRNAs compared to protein-coding genes (Figure 1H). Interestingly, a vast majority of long noncoding SEAT genes overlapped cis-regulatory modules, suggesting their potential regulatory roles (Figure 2I). Overall, our findings showed similar features of long noncoding SEATs and annotated lncRNAs in terms of transcripts per gene, number of exons, expression levels and overlapping with cis-regulatory modules compared to protein-coding genes which were consistent with previous studies (Azlan et al., 2019; Cabili et al., 2011; Chow et al., 2019; Palma et al., 2025).

**Figure 2.**
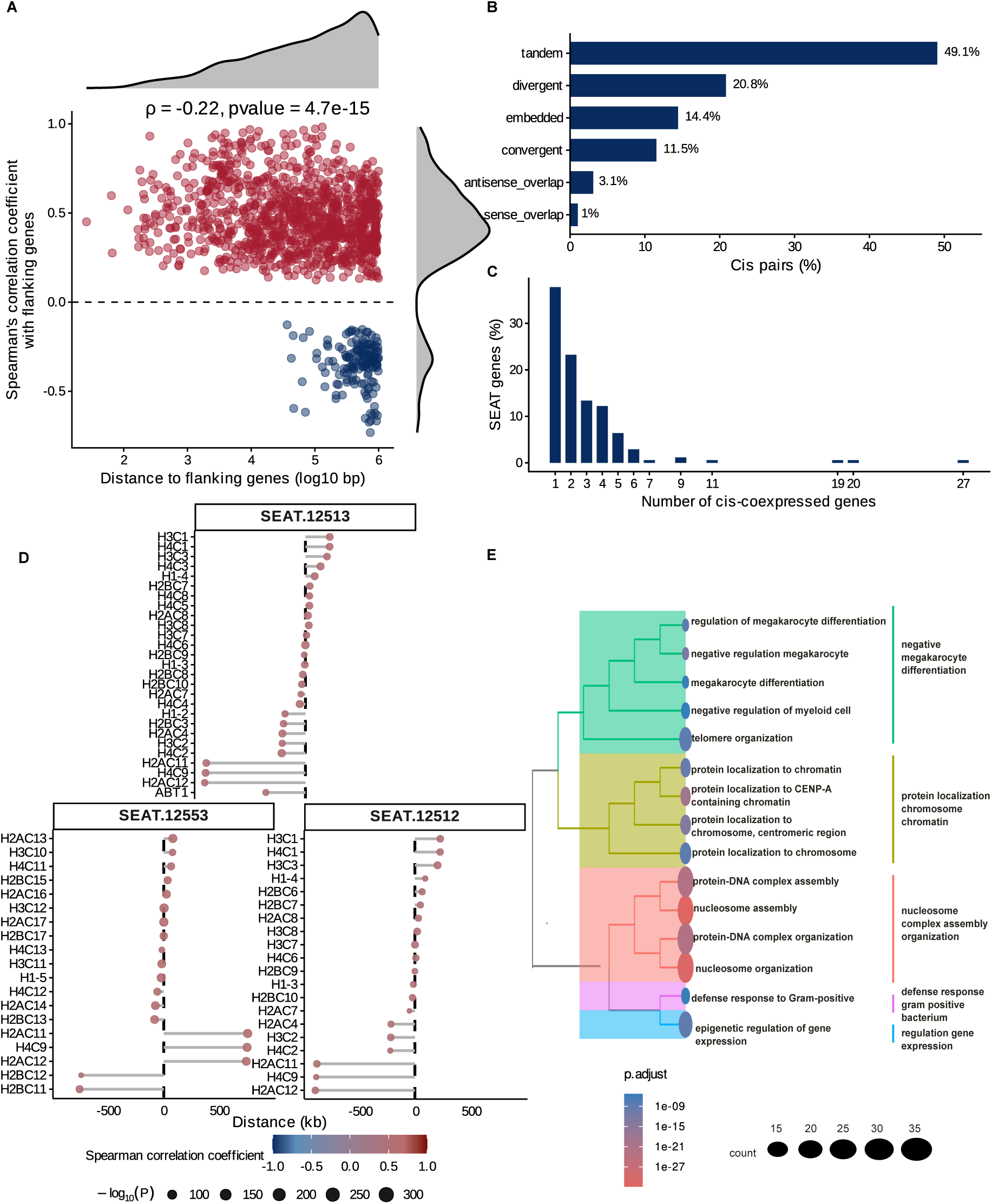
Co-expression of long noncoding SEAT genes with adjacent genes. (A) Relationship between genomic distance and co-expression between long noncoding SEAT genes and adjacent genes. (B) Genomic and strand configuration distribution of long noncoding SEAT genes and co-expressed adjacent genes. (C) Number of significantly co-expressed cis genes per long noncoding SEAT gene. (D) Correlation vs distance of long noncoding SEAT genes with histone cluster. (E) Gene ontology enrichment analysis of cis co-expressed protein coding genes.

### Co-expression between long noncoding SEAT and adjacent genes

We assessed a potential cis-regulatory function of long noncoding SEAT genes by analyzing their co-expression patterns with adjacent genes within 1Mb. We counted 20246 pairs of SEAT-adjacent genes, of which 1277 pairs were significantly correlated based on permutation-derived empirical p-values. Of these, 485 pairs were retained with |rho| > 0.5, representing 172 long noncoding SEAT genes (Supplementary Table S4). Of note, the strength of this co-expression tended to decrease with the genomic distance (rho = −0.22) (Figure 2A). Most of long noncoding SEAT genes were co-expressed simultaneously with both lncRNAs and protein-coding genes (Supplementary Figure 1A). A large proportion of long noncoding SEAT genes showed a tandem and divergent genomic orientation relative to their paired genes, 49.1% and 20.8% respectively (Figure 2B). Moreover, both tandem and divergent long noncoding SEAT genes were positively correlated with their adjacent genes (Supplementary Figure 1B).

The majority of long noncoding SEAT genes were co-expressed with a single neighboring gene (37.79%) (Figure 2C). However, 6 long noncoding SEAT genes (*SEAT.12512*, *SEAT12513*, *SEAT.12553*, *SEAT.6948*, *SEAT.708*, *SEAT.8694*) were co-expressed with multiple adjacent genes. Remarkably, co-expressed partners of *SEAT.12512*, *SEAT.12513*, *SEAT.12553* were predominantly histones genes (Figure 2D), those of SEAT.8694, SEAT.708 were mainly inflammatory response genes, whereas those of *SEAT.6948* were more heterogenous (Supplementary Figure 1C). Interestingly, the SEAT genes sharing a common set of cis-associated genes exhibited limited direct co-expression (Supplementary Figure 1D, 1E, 1F). These findings suggest that these SEAT genes could have distinct regulatory interactions converging on common cis co-expressed genes.

A Gene Ontology (GO) enrichment analysis showed that co-expressed adjacent coding-protein genes involved in epigenetic regulation, megakaryocyte differentiation and immune response notably that involving the MHC class I complex (Figure 2E, and Supplementary table 5). A Reactome enrichment analysis highlighted histone acetylation and deacetylation, regulation of *CDH1* gene transcription and pre-notch transcription translation (Supplementary Table 6). These results demonstrated that long noncoding SEAT genes were co-expressed with protein-coding genes implicated in pathways highly relevant for the pathophysiology of sepsis.

### Altered usage transcript of cis-co expressed genes between long noncoding SEAT^low^ and SEAT^high^

We performed differential transcript usage (DTU) analysis on 485 significant pairs. For each pair, we evaluated the relative usage of transcripts derived from cis co-expressed genes depending on the expression level, low or high, of the paired SEAT. After DRIMSeq filtering, 219 pairs were retained, of which 181 pairs showed a globally different distribution of transcripts when the expression level of the paired SEAT was high (SEAT^high^) compared to low (SEAT^low^) (FDR < 0.05). Among these pairs, 37 were designated as strong DTU pairs as they harbored at least one significant transcript (adj_pvalue < 0.05 and abs(delta_usage) ≥ 0.1). Whitin this subset, 21 pairs were selected for the downstream analyses (Supplementary Figure 2A and Supplementary Table 7) as they could be defined as reciprocal pairs comprising at least bidirectional transcripts usage changes with an absolute delta_usage ≥ 0.1 between SEAT^high^ and SEAT^low^. We identified 44 such transcripts with substantial usage changes in both directions revealing a redistribution of relative transcript usage across significant genes. Most of these were histone genes (*H4C9*, *H2AC11*, *H4C8*, *H2BC11*, *H3C10*) consistent with the role of lncRNAs as epigenetic regulators. The differentially used transcripts were 72% protein-coding, 9% were annotated as lncRNA, 9% retained intron, 2% nonsense_mediated_decay and 2% protein_coding_CDS_not_defined (Supplementary Figure 2B). Accordingly, a high percentage of protein-coding transcripts showed an increase in their usage with SEAT^high^. In contrast, the entire set of transcripts classified as nonsense mediated decay showed a decrease in their usage with SEAT^high^ (Supplementary Figure 2C). To characterize changes in isoform composition between SEAT^low^ and SEAT^high^, we evaluated the relative transcript proportion within its gene. Based on the delta_usage, we selected the top three pairs with protein-coding genes (SEAT.14620-STOML2, SEAT.14871-GNG10, SEAT.9991-ASCC2 and SEAT.9993-ACSS2) (Figure 3A). For *STOML2*, transcript proportions were markedly redistributed, although the predominant transcript ENST00000356493.10 remained the largest component (56% to 77%) between SEAT.14620^low^ and SEAT.14620^high^. For *GNG10*, the predominant canonical transcript ENST00000374293.5 in SEAT.14871^low^ decreased from 53.1% to 31.7%, while ENST00000856100.1 increased from 22% to 37% and showed the highest relative usage in SEAT.14871^high^. For *ASCC2*, the predominant transcript ENST00000492821.1 that belongs to the family of retained intron in SEAT.9993^low^ and SEAT9991^low^ shifted to a less-used transcript in SEAT.9993^high^ and SEAT.9991^high^ compared to other protein-coding transcripts. We observed that the relative distribution of most of transcripts (75%) was accompanied with transcript abundance changes (Supplementary Figure 2D). Of note, among the 21 reciprocal pairs, only 7 pairs showed a switch of transcript category. The categories showing the greatest stability between SEAT^low^ and SEAT^high^ were protein-coding and lncRNAs (Figure 3B). After that, we investigated the structure of transcripts of reciprocal events to explore whether they differ structurally. For *STOML2*, ENST00000487490.1 showed a distinct exon composition, exon length and 5’ boundaries. For GNG10, ENST00000856100.1 transcript exhibited different exon composition and length (Figure 3C). For *ASCC2*, the shorter transcript ENST00000492821.1 displayed an alternative polyadenylated 3’end. Moreover, *STOML2* and *ASCC2* showed a shift from protein_coding_CDS_not_defined and retained_intron respectively to protein_coding category whereas *GNG10* maintained the same category (protein-coding). Other modifications such as alternative 5’ splice site, alternative 3’ splice site, alternative first/last exons were also identified among the remaining pairs. Altogether, these data showed an altered transcript composition of co-expressed cis genes between SEAT^low^ and SEAT^high^, suggesting a further major level of regulation by SEAT.

**Figure 3.**
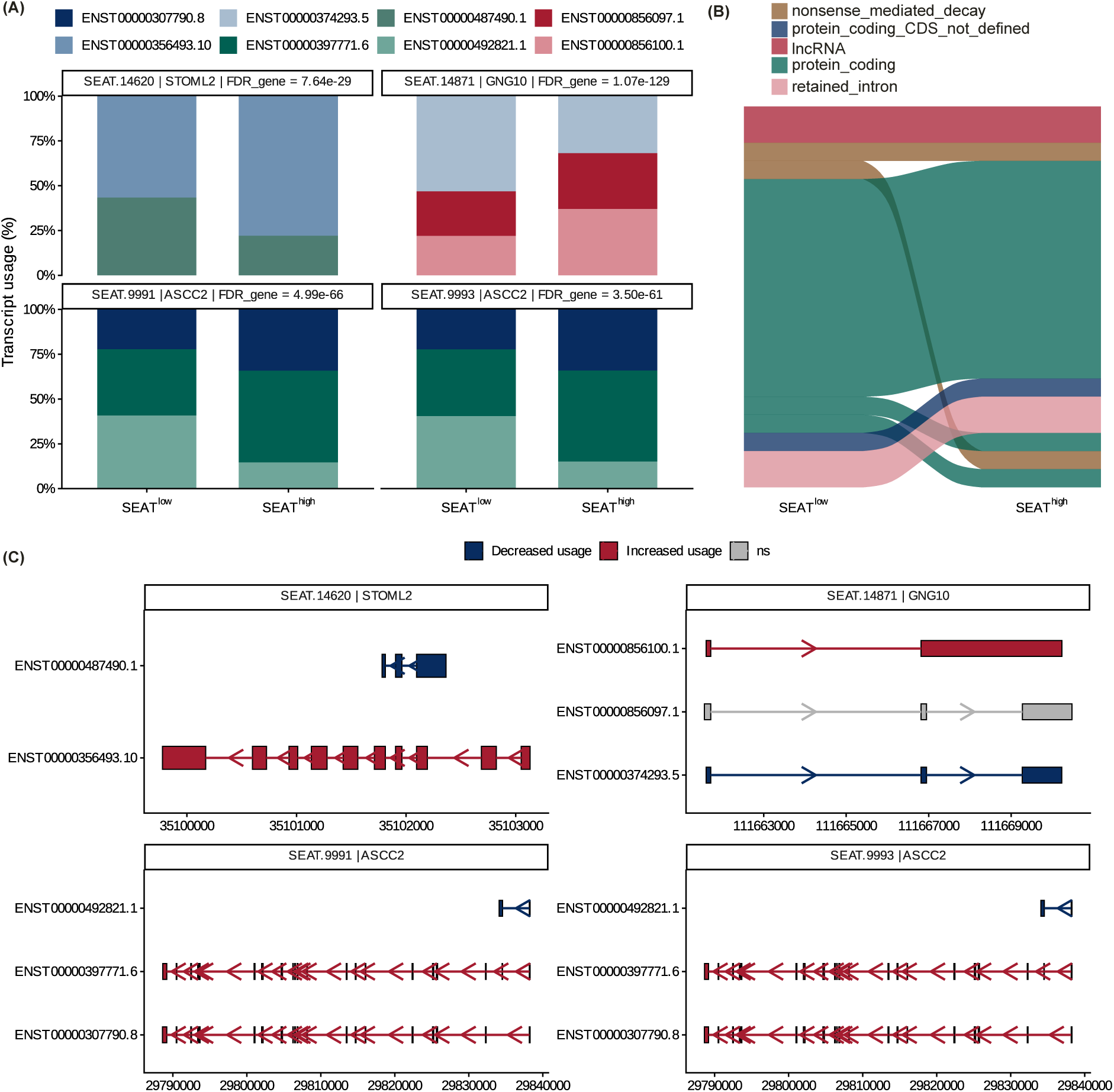
Reciprocal pairs with differential transcript usage of cis co-expressed genes depending on the expression level, low or high, of their SEAT partner. (A) Estimated proportion of individual transcripts of 3 genes, *STOML2*, *GNG10* and *ASCC2*. (B) Differential transcript usage by transcript category. (C) Transcript structure of *STOML2*, *GNG10*, *ASCC2* genes.

### Distinct expression patterns of long noncoding SEAT genes

A large number of lncRNAs exhibit a strong cell, tissue and context-specific expression patterns, thereby participate in the onset and the progression of multiple diseases (Cabili et al., 2011; Mouhou et al., 2025; Nadukkandy et al., 2025). Therefore, we conducted differential gene expression analysis between 2 clinical presentations of sepsis including sepsis-induced acute respiratory distress syndrome (ARDS) and septic shock. In total, 4573 differentially expressed genes (DEGs) (FDR < 0.05) were identified between both these clinical presentations. Among these genes, we detected 123 long noncoding SEAT genes with 75 downregulated and 48 upregulated in septic shock compared to sepsis induced ARDS (Figure 4A). Moreover, SEAT.1162 and SEAT.4958 were prominently downregulated genes in septic shock compared to sepsis-induced ARDS (FDR <0.01). Conversely, SEAT.8313 and SEAT.8739 exhibited a pronounced upregulation (FDR<0.01) (Figure 4B).

**Figure 4.**
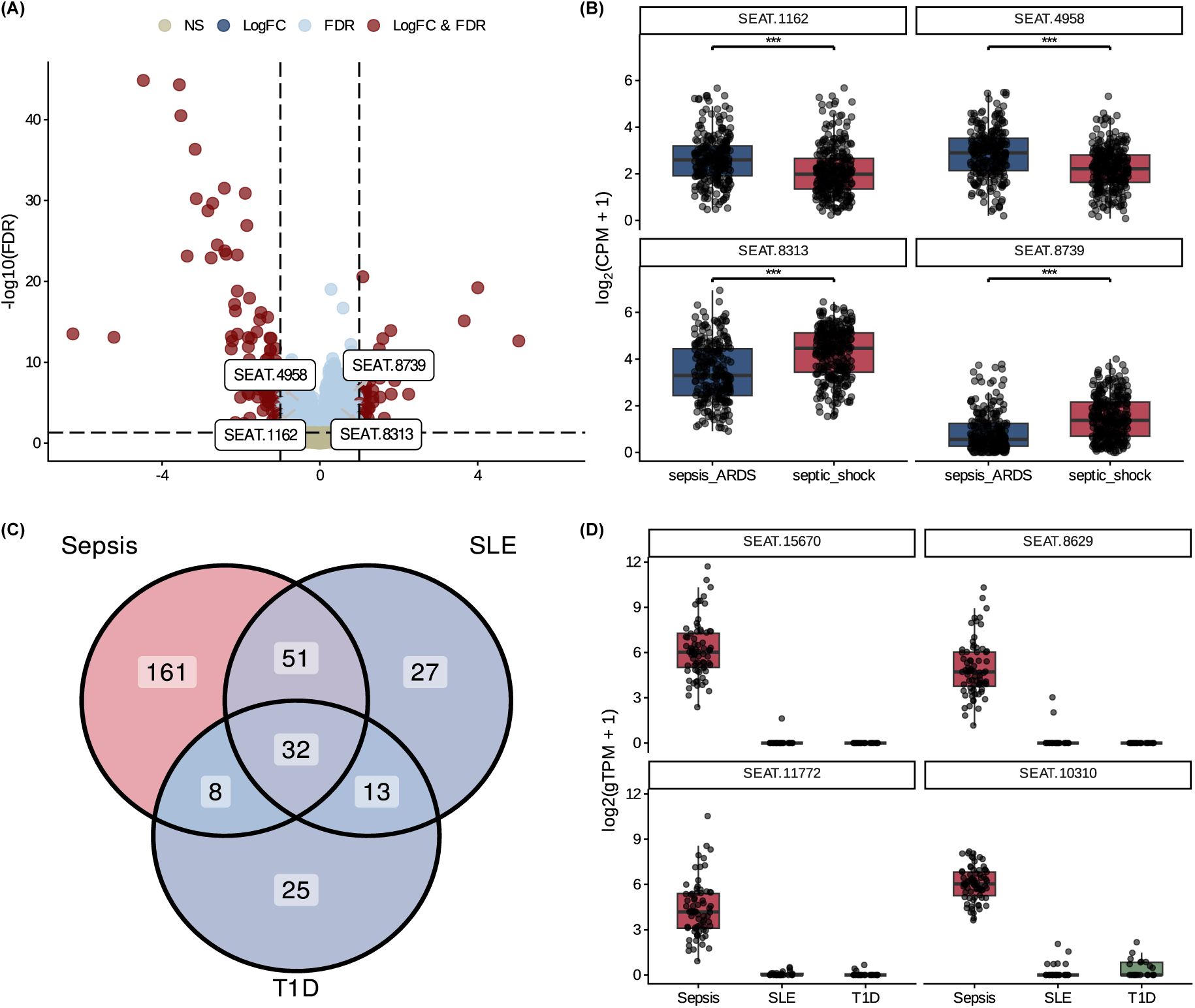
Expression specificity of long noncoding SEAT genes. (A) Differentially expressed gene analysis between patients with septic shock and sepsis-induced ARDS. (B) Expression pattern of 2 long noncoding SEAT gene up and downregulated in each condition. (C) Distribution of long noncoding SEAT genes detected in independent cohorts *GSE243217* (sepsis patients), *GSE122459* (patients affected with systemic lupus erythematosus) and patients with type 1 diabetes (D) Expression pattern of 4 long noncoding SEAT sepsis-specific genes.

Finally, we examined the reproducibility and the specificity of SEATs in independent datasets from sepsis patients (GSE243217) (Muratsu et al., 2024), patients affected with systemic lupus erythematosus (SLE), a disease involving sterile systemic inflammation (GSE122459) (Tokuyama et al., 2018a) and patients affected with type 1 diabetes (T1D), a chronic autoimmune disease targeted at the insulin-producing cells of the pancreas (Figure 4C). Interestingly, 252 SEAT genes were found in sepsis patients. Among these, 161 were detected exclusively in sepsis patients versus 27 and 25 in SLE and T1D diabetes patients, respectively. A total of 104 SEAT genes were shared between sepsis, SLE and or T1D patients. Remarkably, several sepsis-specific SEAT genes exhibited substantial expression levels, such as SEAT.15670, SEAT.8629, SEAT.11772 and SEAT.10310 (Figure 4D).

## Discussion

Emerging evidence revealing that noncoding transcripts account for a substantial proportion of transcripts (∼ 60%) rather than protein-coding transcripts in mammalian transcriptome have promoted a significant shift toward leveraging noncoding sequences as potential regulators (Djebali et al., 2012; Mercer & Mattick, 2013; Ørom et al., 2010). Despite the evolution of high-throughput sequencing technologies, the catalog of lncRNAs remains incomplete, due to their unspecific nucleotide sequence, lack of phylogenetic conservation and highly restricted expression patterns in cell-type, tissue-, and state specific manner (Amaral et al., 2023; Cabili et al., 2011; Derrien et al., 2012; Hon et al., 2017; Mouhou et al., 2025; Uszczynska-Ratajczak et al., 2018). Thus, existing catalogs contain incomplete and fragmented transcripts (Amaral et al., 2023; Derrien et al., 2012). Of note, many of unannotated lncRNAs have been identified in high risk conditions (Ounzain et al., 2015b; Pinskaya et al., 2019). While a number of recent studies have reported the involvement of lncRNAs as potential modulators in sepsis (L. Cheng et al., 2020; Y. Cheng et al., 2021, 2023; Liu et al., 2023), a systematic search for lncRNAs in sepsis has not been implemented yet.

Through this work, we developed a modular framework and identified 777 novel long noncoding SEATs. We found that they exhibited common characteristics with annotated lncRNAs regarding the number of transcripts per gene, of exons, their distribution across chromosomes and low expression compared to protein-coding genes. This is consistent with previous studies reporting their unusual nature and features (Azlan et al., 2019; Cabili et al., 2011; Chow et al., 2019; Palma et al., 2025). Additionally, the observed overlap of long noncoding SEATs with cis-regulatory modules emphasizes the likelihood of regulatory functions through the transcription of enhancer-associated lncRNAs as previously reported (Engreitz et al., 2016; Gil & Ulitsky, 2018; Ørom & Shiekhattar, 2011; Tan et al., 2020). Moreover, the higher percentage of overlap of long noncoding SEAT gene with repetitive sequences further supports the hypothesis that these sequences might contribute to their emergence (Kapusta et al., 2013; Kapusta & Feschotte, 2014). Conversely, the recorded length of long noncoding SEATs surpassed that of annotated lncRNAs and thus deviates from standard literature (Cabili et al., 2011; Derrien et al., 2012; Palma et al., 2025). However, this finding is supported by Ma et al., who distinguished three classes of lncRNA depending on their length, small (200 ∼ 950nt), medium (950 ∼ 4800nt) and large (∼ 4800nt). Further evidence from Zhang et al., highlighted that Stringtie captured longer transcript compared to other approaches (Ma et al., 2013; T. Zhang et al., 2026).

The cis-regulatory role of lncRNAs can be mediated by multiple processes including transcriptional, post-transcriptional and epigenetics mechanisms (Gil & Ulitsky, 2020)(P. Zhang et al., 2019). Despite the inverse relationship between co-expression of cis genes SEATs pairs and their genomic distance, our study showed that certain lncRNAs might have a potential regulatory effect beyond traditional proximity constraints (Jing et al., 2025; Sarropoulos et al., 2019). Interestingly, pairwise analysis (long noncoding SEAT – adjacent genes) revealed widespread positive co-expression reflecting a potentially shared chromatin accessibility and transcriptional activation (Celik et al., 2019; Ferrer & Dimitrova, 2024). Conversely, the fewer negative correlations identified suggested a potential mechanism of transcriptional interference (Shuman, 2020). Accordingly, these regulatory mechanisms predominate depending on genomic orientation and overlapping configuration of lncRNAs relative to flanking genes (Das et al., 2024; Engreitz et al., 2016; Ning et al., 2017).

A subset of long noncoding SEAT genes (*SEAT.12512*, *SEAT12513*, *SEAT.1255)* was positively co-expressed with histone genes, consistent with their involvement in epigenetic mechanisms (Bure et al., 2022; Poloni et al., 2024; Zhao et al., 2020). Reactome analysis of co-expressed protein-coding genes revealed a range of regulatory processes including gene expression regulation at distinct levels and notably regulation of *CDH1* and pre-*NOTCH* transcription translation. Consistently, the impairment of *CDH1* has been linked to an increased intestinal permeability and bacterial translocation and thereby associated with sepsis severity (Flemming et al., 2015; R.-Y. Zhang et al., 2010). On the other hand, it is well established that *NOTCH* signaling is a key player in inflammatory regulation and endothelial dysfunction during sepsis (Gallenstein et al., 2023; W. Li et al., 2022). These findings provide a valuable framework for further investigations.

Traditionally, most of transcriptomics studies focused on gene expression profiling, disregarding the relative abundance changes of alternative isoforms that can elucidate imperceptible events at the gene level. We thus assessed the differential transcript usage of co-expressed adjacent genes depending on their SEAT^low^ and SEAT^high^ partner profile. Among significant DTU events, those affecting protein-coding transcripts were the most abundant in agreement with a previous study (Dick et al., 2020). Our analysis revealed 21 reciprocal pairs SEAT^low^ and SEAT^high^ profile, whereby the expression level of a SEAT is associated with redistribution of transcript usage of their cis gene partners. Of these, histone genes *(H2BC11, H4C9, H3C10, H4C8, H2AC11)* which are involved in the regulation of *CDH1*, and pre-*NOTCH* have shown a redistribution of transcripts depending on the expression of SEAT. This finding warrants further investigation to elucidate the underlying mechanism. On the other hand, the predominant transcript ENST00000356493.10 of *STOML2* remained the largest component while the minor ENST00000487490.1 transcript *STOML2* decreases further in SEAT.14620^high^. Recently, Zhu et al., have demonstrated that *STOML2* was associated with inflammasome activation and subsequently with sepsis severity via the hyperacetylation on K221 site of canonical isoform ENST00000356493.10 (Y. Zhu et al., 2026). However, the minor transcript ENST00000487490.1 lacks the K221 site suggesting probably its structural stabilizer role. This insight opens a promising avenue for further investigation to elucidate whether SEAT.14620 could have an impact in this signaling. Similarly, the predominant transcript ENST00000374293.5 of *GNG10* became the minor in SEAT.1487^high^. Moreover, ENST00000492821.1 of *ASCC2* categorized as dominant transcript in both SEAT.9993^low^ and SEAT9991^low^ shifted to a less-used transcript SEAT.9993^high^ and SEAT.9991^high^. Of note, this switch occurs between ENST00000492821.1 classified as retained intron to other protein-coding transcripts (ENST00000307790.8 and ENST00000397771.6) in both SEAT.9993^high^ and SEAT.9991^high^. Importantly, *ASCC2* is a ubiquitin-binding scaffold protein implicated in the DNA repair and ribosome quality control (Lombardi et al., 2022). Interestingly, ENST00000307790.8 and ENST00000397771.6 contain the ubiquitin-binding domain (CUE) which recognize the ubiquitin signals particularly K63-linked chains triggering the recruitment of the ribosome-rescue machinery (Lombardi et al., 2022). This observation suggests that SEAT.9993 and SEAT.9991 might participate in DNA damage repair through *ASCC2*. Moreover, most of the transcripts belonging to these pairs also underwent changes in their abundance. These findings underscore distinct but complementary facets of transcriptional fluctuations. Secondly, we showed that a substantial number of changes in transcript usage occurred between protein-coding transcript isoforms, thereby suggesting further exploration on the functional status of proteins translated from these isoforms (Zhong et al., 2023). Indeed, the structure of transcript belonging to reciprocal DTU events was modulated through distinct mechanisms namely exon length, alternative 5’ splice site, alternative 3’ splice site, alternative first/last exons. These observations demonstrated a plausible association between long noncoding SEATs and alternative splicing or polyadenylation.

A large number of lncRNAs exhibit a strong cell, tissue and context-specific expression patterns, thereby participate in the onset and the progression of multiple diseases (Cabili et al., 2011; Mouhou et al., 2025; Nadukkandy et al., 2025). Regarding the context, four long noncoding SEAT genes were differentially expressed between distinct forms of sepsis including sepsis-induced ARDS and sepsis shock aligning with previous study (Scicluna et al., 2020). Moreover, we showed that a large proportion of long noncoding SEAT genes were specific to sepsis, while others displayed distinct expression patterns consistent with previous reports (Amaral et al., 2023; Cabili et al., 2011; Derrien et al., 2012b; Hon et al., 2017; Mouhou et al., 2025). These results suggest that some long noncoding SEAT genes might provide useful specific markers of sepsis or of its associated phenotypes. However, an extensive screening of samples from patients with various inflammatory and infectious conditions will be necessary to fully substantiate this claim.

In summary, we discovered 705 novel long noncoding SEATs genes in sepsis patients. The functional enrichment studies of potential cis targets of novel long noncoding SEAT genes suggested that they were involved in epigenetics pathway. A subset of these genes was associated with changes in transcript usage of cis targets. Multiple long noncoding SEAT genes were differentially expressed between sepsis-induced ARDS and sepsis shock. The expression of most of long noncoding SEAT genes were reproduced in an external sepsis validation cohort. However, further investigations are necessary to explore on the specific the functions of these long noncoding SEATs in the pathogenesis of sepsis.

## Material and methods

### Patients and study design

This study is conducted as part of the University-hospital research Rapid rEcognition of COrticosteRoiD resistant or sensitive Sepsis project (RHU RECORDS) enrolled a total of 758 patients. Most samples were collected on the day of admission in ICU. For a few patients, samples collected at Day 1 or Day 7 post-admission were also available. Altogether, a total of 818 blood samples were analyzed in the present study. These samples belonged to two cohorts, including RECORDS Observational (169 samples) and RECORDS Trial, an adaptative double-blind randomized clinical trial (659 samples). Upon admission, 5ml of blood samples were promptly collected from patients and were preserved in PAXgene tubes. The trial protocols were approved by the Ethics Committee (CPP) of Dijon, France on April 6, 2020 and The Agence Nationale pour la Sécurité du Médicament on April 9,2020. Written informed consent was obtained from all participants or their legally authorized representatives, and where applicable, deferred written informed consent was obtained. All authors were granted complete and independent access to the data, and they affirm the integrity, accuracy, and comprehensiveness of the data and analyses, as well as adherence to the study protocol.

### RNA extraction (QC and qualification)

Total RNA was isolated from whole blood in PAXgene tubes using Monarch Total RNA Miniprep Kit (New England Biolabs) according to the manufacturer’s instructions. RNA concentration and integrity were measured with a Quantus Fluorometer and LabChip® GX Touch ™ nucleic acid analyzer (PerkinElmer), respectively. Samples with RNA integrity number (RIN) > 7 were selected for sequencing.

### Library preparation and short-read sequencing

Samples are grouped and sequenced independently at three different centers. For the subset sequenced at genomic platform of the faculty of Simone Veil (University of Versailles Saint-Quentin), libraries were prepared using NEBNext® rRNA Depletion Kit (New England Biolabs) and sequenced on an Illumina NextSeq 500/550 generating 75 bp paired-end reads. For the subset sequenced at National Center for Research in Human Genomics (CNRGH), libraries were synthesized using Ribo-Zero Plus rRNA Depletion Kit (Illumina). For the latest subset sequenced at the Institute of Brain (ICM), libraries were generated using Ribo-Zero Plus rRNA Depletion Kit (Illumina). RNA-seq for these samples was performed on an Illumina NovaSeq X Plus; yielding paired-end 100 bases sequences.

### Library preparation and long-read sequencing

Libraries were prepared following the full-length cDNA Sequencing (SQK-PCB114.24) as per the manufacturer’s instructions. The input RNA amount ranged from 5 to 250 ng with a RIN > 6.5 per sample as measured by a Qubit fluorometer (Thermo Fisher Scientific) and a TapeStation 4200 (Agilent technologies) respectively. After the completion of library preparation, the reversed-transcribed and adapted RNA was sequenced on a PromenthION 2 Solo (P2 Solo, Oxford Nanopore technologies) using R10.4.1 flow cell (FLO-MIN114). Library preparation and long-read sequencing were performed at the genomic platform of Institute of Integrative Cell Biology (I2BC, University of Paris Saclay).

### Basecalling and alignment

Dorado (v7.6.8) was used for basecalling of samples sequenced with Oxford Nanopore Technologies to generate super accurate reads. Fastq files from long read sequencing were checked by Nanoplot (v1.44.1) and chopper (v0.10.0), retaining reads with a mean quality ≥ Q10 and length ≥ 200 bp (De Coster & Rademakers, 2023). Conversely, Fastq files from short read sequencing were trimmed of low-quality bases and read-through adapters using fastp (v0.23.4) (S. Chen et al., 2018; Ewels et al., 2016). After completion of the quality control, reads were aligned using Minimap2 (v2.29-r1283) with presets “-ax splice -t 12” and STAR (v2.7.11b) for nanopore long read and short read sequencing data, respectively (Dobin et al., 2013; H. Li, 2018, 2021). BAM files from long read sequencing generated after alignment were evaluated by cramino (v1.0.0) (De Coster & Rademakers, 2023). Gencode GRCh38.p14 v49 genome and transcriptome human references were used as the references.

### SEAT identification pipeline

Transcript assembly was performed using Stringtie (v2.2.3) by processing BAM files and combining short and long RNAseq read alignments with the “--mix” option and guided by Gencode (v49) reference annotations using “-G” option (Shumate et al., 2022). To ensure quality control of the transcripts, “-c 2”, “-s 10” and “-f 0.1” options were considered to represent the minimum coverage for multi-exon transcripts, minimum coverage for single-exon transcripts and the minimum isoform fraction respectively on each sample. Subsequently, GTF files per-sample were collapsed into one non-redundant consensus assembly by using “--merge” option. Using the option “-m 200” only transcripts with length ≥ 200 nt were retained in this non-redundant transcript set (M. Pertea et al., 2016). Eventually, the assembled transcripts were then compared with the reference annotation (Gencode v49) and categorized using Gffcompare (v0.12.9). Transcripts with class code “u”, “i”, “x”, “y” subsets were retained as novel loci (Burset & Guigó, 1996; G. Pertea & Pertea, 2020; M. Pertea et al., 2016). The coding potential were assessed using ezlncPred (v1.0) including cnci (score<0), cpat (coding_potential < 0.364) and cpc2 (coding_probability <0.5) (Kang et al., 2017; Sun et al., 2013; Wang et al., 2013). Transcripts with coding potential below the cutoff were included. The pipeline exploring novel transcripts is shown in (Figure 1).

### Transcript and gene quantification

For transcript and gene quantification, a decoy-aware index was built using a concatenated transcriptome of Gencode (v49) and the assembled transcripts using Salmon (v1.10.1) (Patro et al., 2017). Thereafter, lowly expressed genes defined as those with the sum of raw counts across the samples was below the total number of samples were discarded. Retained genes were normalized with edgeR (v4.8.2) using the Trimmed Mean of M-value (TMM) method (Robinson et al., 2010).

### Cis-acting target gene prediction (Annotation SEATs candidates)

For cis-target gene coexpression, bedtools (v2.31.1) was used to identify annotated genes by Gencode (v49) within a 1M bp window upstream or downstream of SEATs genes. Expression levels of these annotated genes with SEATs were correlated with the Spearman method. Eventually, permutations tests were conducted using the empirical null distribution built from distal pairs (genes on different chromosome or beyond 1M bp). Genes with |Rho| ≥ 0.5 and empirical P value < 0.05 were kept. Finally, gene ontology (GO) and Reactome enrichment analyses were performed on the list of correlated cis genes using clusterProfiler R package (v4.18.4) and ReactomePA (1.54.0) respectively.

### Differential transcript usage analysis

Estimated transcript counts (TPM) were imported into R (v4.5.3) using the function “countsFromAbundance = dtuScaledTPM” of tximport (v1.38.2) (Soneson et al., 2016). Genes with number of transcripts less than 2 and transcripts with zero read counts were filtered out. Selected transcripts were expressed with a minimum of 10 counts in at least 3 samples, representing at least 10% of all gene transcripts. Differential transcript usage between samples expressing low level of SEAT (SEAT^low^) and those expressing high levels of SEAT (SEAT^high^) was performed using the option dmFilter of DRIMSeq (v1.38.0) and stageR (v.1.32.0) to control the overall false discovery rate at the gene level and maintaining the resolution at transcript level (Nowicka & Robinson, 2016; Van den Berge et al., 2017).

### Differential gene expression analysis

Differential gene expression analysis was performed using edgeR (v4.8.2) to compare patients across disease state (sepsis_ARDS, sepsis_shock) adjusting for SARS-CoV-2 infection status, sequencing platform and blood sampling day as covariates in the statistical model. Differentially expressed genes were listed with edgeR, using an FDR < 0.05.

### Publicly available RNA-seq data

Retrospectively, omics datasets were retrieved from the Gene Expression Omnibus (GEO) database and downloaded from the NCBI SRA website. Three RNA-seq datasets were included: whole-blood bulk RNA-seq (GSE243217) from 22 patients with bacterial sepsis, 35 COVID-19 patients, 15 healthy subjects, which was used to validate the expression of SEATs in an independent dataset; peripheral blood mononuclear cells bulk RNA-seq data (GSE122459) from 20 patients with systemic lupus erythematosus and 6 healthy controls; peripheral blood mononuclear cells bulk RNA-seq data from 21 patients with type 1 diabetes (in preparation, Claire Vandiedonck) for testing the specificity of SEATs (Muratsu et al., 2024; Tokuyama et al., 2018).

### External validation of gene expression

The list of candidate genes (705 SEAT genes) was evaluated in independent external cohorts. Gene expression was quantified using gene-level transcripts per million (gTPM). Only genes with cumulative gTPM across all patients was greater than the total number of patients were considered reproducibly detected in the corresponding cohorts.

## Code availability

The bioinformatic pipeline for identification of long noncoding sepsis-associated transcripts (SEATs) is publicly available on GitHub and on Zenodo at (https://doi.org/10.5281/zenodo.24345725) (alaamslmane, 2026).

## Acknowledgement

Funding information: RHU RECORDS (France 2030 program, ANR-18-RHUS-0004), iRECORDS (ERA PerMed, JTC_2021), IHU SEPSIS (France 2030 program, ANR-23-IAHU-0004), LoRNA_Sepsis (Univ Paris-Saclay, GS LSH 2024-22).

---

**Supplementary Figure 1.**
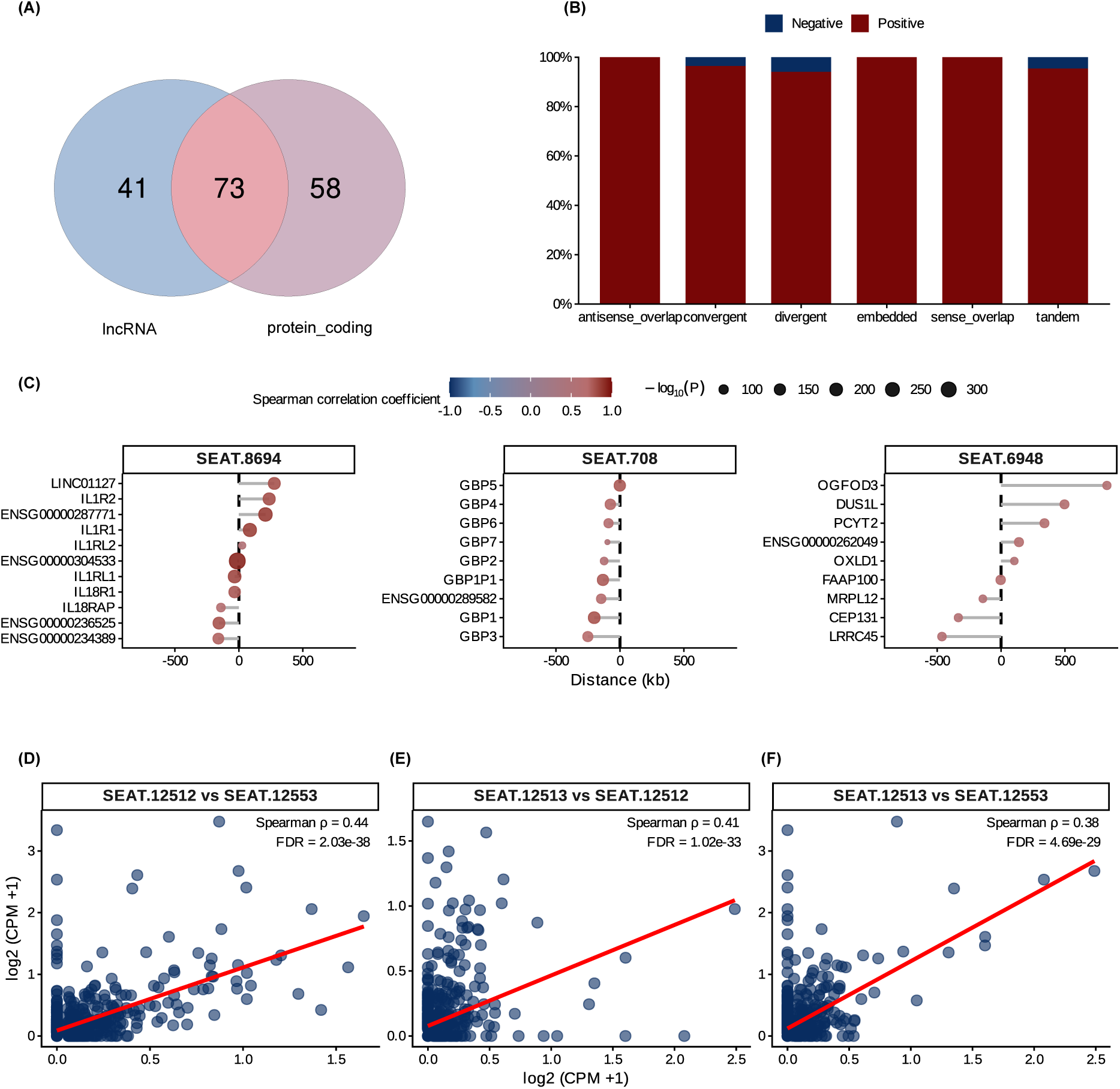
Relationship of long noncoding SEAT genes and their cis genes. (A) Distribution of co-expression by biotype of cis partner. (B) Percentage of correlation directions by genomic and strand configuration. (C) Correlation of three long noncoding SEAT genes with their neighbor genes (D-F) Correlation among 3 long noncoding SEATs, themselves correlated with histone gene cluster.

**Supplementary Figure 2.**
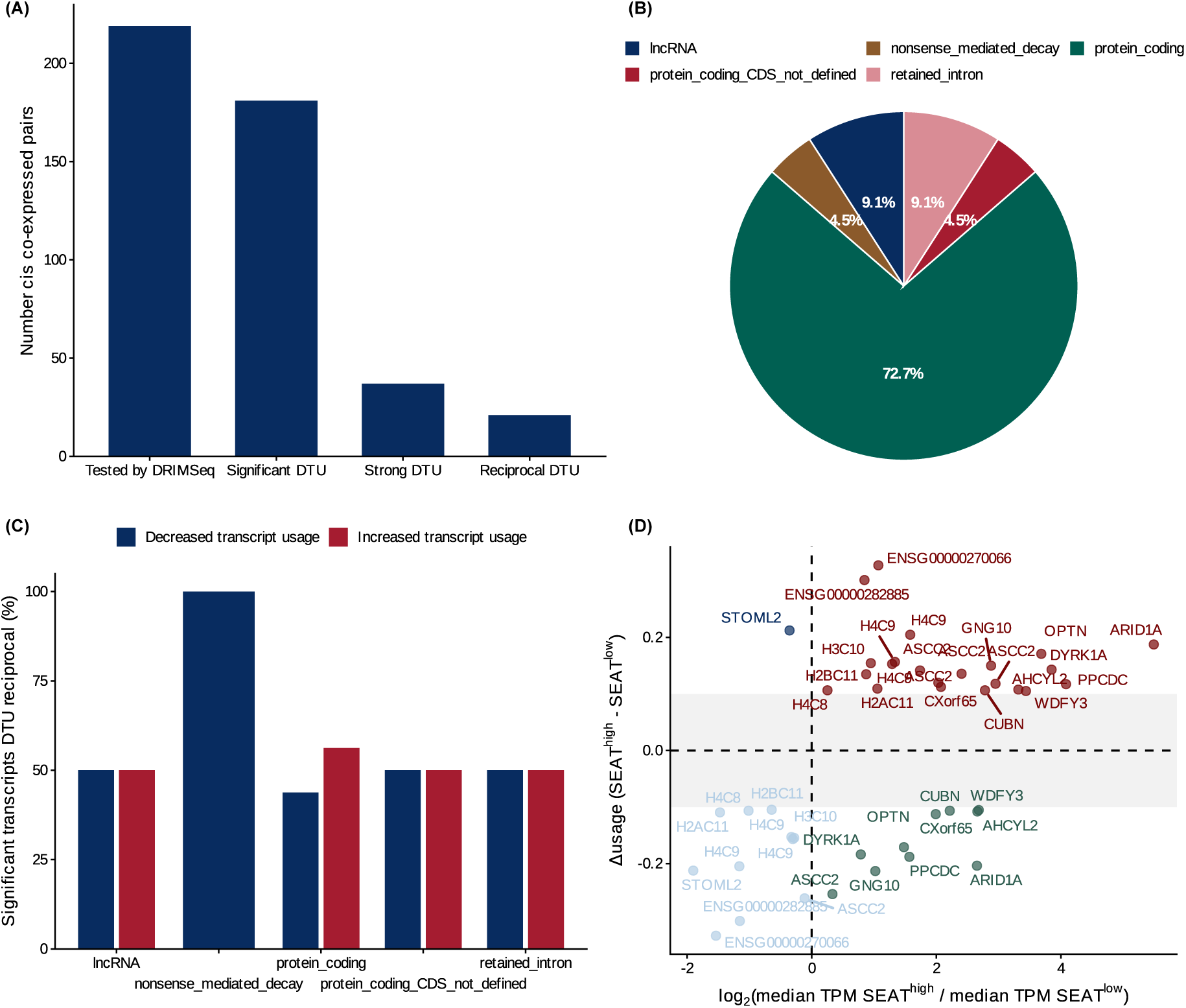
Differential transcript usage of cis co-expressed genes between the paired SEAT^high^ and SEAT^low^ profile. (A) Distribution of pairs based on filtering strategy. (B) Distribution of significant transcripts by category. (C) Percentage of transcript usage direction by biotype. (D) Usage vs abundance of significant transcripts of reciprocal pairs.

